# Flipping the unflippable: simulating lipid-dependent topological inversion of lactose permease

**DOI:** 10.64898/2026.12.11.773278

**Authors:** Semen Yesylevskyy, Zuzana Janáčková, Mikhail Bogdanov

## Abstract

Conventional dogma states that a prohibitively high thermodynamic barrier prevents the flipping of integral membrane proteins after their insertion into the membrane. Lactose permease LacY of *Escherichia coli* is the best studied exception from this rule. Its N-terminal domain is flipped in membranes without phosphatidylethanolamine (PE) and returns to the native orientation when PE is resupplied post-insertionally, and re-inverts again when PE is subsequently diluted out, both *in vivo* and *in vitro*. The structural pathway of this inversion is still unknown. In this work we simulated rotation of the N-terminal domain and computed the free energy profile of the inversion for the first time using the combination of coarse-grained and atomistic MD simulations. This captures the environmental-dependent nature of the rotation barrier, which is lower in the 1-palmitoyl-2-oleoyl-sn-glycero-3-phosphoglycerol (POPG) membrane in comparison to the 1-palmitoyl-2-oleoyl-sn-glycero-3-phosphoethanolamine (POPE) one, although the relative stability of the inverted state is not reproduced in our model. The rotation changes the protonation of several titratable residues in a non-trivial way. When Asp36 enters the hydrophobic core of the membrane it becomes less charged, while Glu126, Asp240 and other residues at the interface between the N-terminal and C-terminal domains drag water with them and become increasingly ionized. Ultimately, the solvation of carboxyl-containing residues alters the effective chemical identity and partitioning behavior of their ionized forms, lowering the energetic barrier to transmembrane protein flipping. This is in agreement with the effect of E126Q and D240I mutations that prevent the inversion. This work is the first computational study of the post-insertional topological flipping of the whole protein domain, which demonstrates that this problem is now computationally tractable and provides insights into its molecular mechanism.

## Introduction

It is generally assumed that the topology of membrane proteins with several transmembrane helices is fixed after their insertion into the membrane, and that proteins cannot “flip-flop” across the nonpolar core of the lipid bilayer because of a very high energy barrier. However, some membrane proteins change their orientation reversibly after the insertion when the lipid composition of the membrane is changed^1–4^, the membrane is stretched^5^ or depolarized^6^, the cytoplasmic extramembrane domains (EMDs) are phosphorylated^7^, or strong translocation^1,8^ or retention signals^1,9^ are introduced. These results changed the view of how membrane proteins obtain their topology^10,11^ and of the molecular basis of the diseases caused by wrong topology (topopathies)^12^.

In membrane proteins of all organisms, the orientation of the transmembrane segments is determined mainly by the positively charged residues in the flanking loops, which stay on the cytoplasmic side of the membrane (the Positive-Inside Rule)^13,14^. These basic residues are four times more frequent on the cytoplasmic side, where negatively charged residues are also present^15^. The Positive-Inside Rule mostly ignores the negatively charged residues, but acidic residues can act as translocation signals^1,8,16–18^. About 10% of membrane proteins do not follow the Positive-Inside Rule^15^, and some of them can move negatively charged cytoplasmic domains across the membrane under certain conditions^19^. Earlier studies missed the translocation effect of the negatively charged residues and the statistical significance of their distribution across the membrane^15^.

The lactose permease LacY of *Escherichia coli* is the first discovered and the most studied flip-flopping protein ^20^. LacY is organized into two pseudo-symmetrical bundles of six transmembrane helices, the N-terminal (N6) and the C-terminal bundles^21^. PE is required for the correct folding and the transport function of LacY^22^. The N6 bundle, whose cytoplasmic EMDs have a net positive charge and contain conserved positively and negatively charged residues, is inverted in *E. coli* cells without PE^1^ and in liposomes (“fliposomes”)^3,4^. The topology of LacY is determined by the balance between the charges of the cytoplasmic domains of the N-terminal bundle and the charges of the lipid head groups. PE reduces the tendency of the negatively charged residues to cross the membrane, and the change of the net charge of a cytoplasmic domain by a single residue prevents the inversion in membranes without PE^1^. The inversion in PE-containing cells or liposomes requires a sufficiently high number of negative charges in the cytoplasmic loops of the N6 bundle^1,8^. Therefore, without PE the negatively charged residues become much stronger translocation signals, while PE decreases their effect, and the positively charged residues keep the loops in the cytoplasm.

Both opposite topologies are present in membranes with intermediate PE content, and their ratio depends on the PE content^2^. There is no threshold PE content at which the topology changes sharply. This suggests that the two forms do not interconvert quickly at a constant lipid composition^2^. The lipid-dependent topology and the switching after the assembly were reproduced in proteoliposomes, where the PE content was increased or decreased after the reconstitution of LacY purified from cells with or without PE^3,4^. These results agree with a low energy barrier between the two forms of LacY in vivo^2^. They also show that the switching is caused mainly by the direct interactions of the lipids with the protein, and not by other effects of the change of the lipid composition.

Single-molecule force spectroscopy (SMFS) showed that about half of LacY molecules adopt a perturbed conformation in POPG membranes, while 95% keep their native conformation in POPE:POPG 3:1 membranes^23^. These results are summarized in reviews^24,25^. They support a probabilistic model of the lipid-dependent flipping, in which PE changes the free energies of the states so that the native topology is more favorable than the inverted one.

The structural and thermodynamic constraints of the protein and the lipid bilayer which control this reversible inversion are not known. The experimental methods measure the exposure of individual residues or the stability of structural segments^3,26^, but they do not show the pathway of the flipping of the N-terminal bundle, its free energy or the role of the lipids. It is not even clear whether the N-terminal bundle rotates as a whole or unfolds and refolds in the inverted orientation.

Experimental models also suggest that transmembrane helix VII adopts a shallow membrane-dipping conformation or leaves the membrane and becomes exposed to the periplasm^1,23^. Helix VII cannot change its orientation after the assembly without unfolding, so the inversion may require larger structural changes than the rotation of a compact bundle. However, LacY remains compact and folded after the flipping^3^, so the flipping probably does not involve complete unfolding.

In order to include the transient interactions of the lipids with the protein and to extend these findings to other membrane proteins, we formulated the Charge Balance Rule^1^. It explains why more anionic lipids increase, and do not decrease, the translocation of the EMDs which have a net positive charge and contain both acidic and basic residues. PE decreases the translocation effect of the negative charges and therefore increases the cytoplasmic retention of the positive charges. The Positive-Inside Rule states that the sequence of a protein alone determines its orientation in the membrane during the assembly, and that this orientation does not change afterwards. In contrast, the “dynamic” Charge Balance Rule^1,24^ also describes the flipping after the assembly. We tested it experimentally for prokaryotic^2,8^ and eukaryotic^19^ membrane proteins assembled in vivo^18,27^ or reconstituted in fliposomes^3^, and monitored the flipping in real time by FRET^4,7^. The rule is also supported by single-molecule force spectroscopy^23^ and structural bioinformatics^28^.

The Charge Balance Rule extends the Positive-Inside Rule and treats the lipids as a cofactor which changes the balance of the charge interactions between the protein and the lipids, both during the assembly and after it. However, this is paradoxical, because protonated Asp and Glu residues enter the low-dielectric core of the lipid bilayer much more easily than the ionized ones^29^.

It is not known how the negative and positive charges determine the topology of membrane proteins at the physical level. The main energy cost of the translocation of a protein across the membrane is the transfer of its charged side chains from water into the low-dielectric core of the bilayer. The laboratories of Gunnar von Heijne and Stephen White used nonproteinogenic aliphatic and aromatic amino acids to show that the insertion by the translocon follows partitioning rules proportional to the nonpolar accessible surface area. However, the solvation parameter of this insertion (6–10 cal/(mol·Å²)) is much smaller than that of the transfer from water to the bilayer (23 cal/(mol·Å²))^30^. This difference is caused by the hydrated interior of the translocon, which is lined by protein-derived amino acids, and by the high free energy cost of the transfer into the membrane. Nevertheless, single or multiple transmembrane domains (TMDs) together with the adjacent EMDs flip reversibly within minutes after the change of the lipid composition or during the assembly, without the translocon or chaperones^4,31^.

The size of a protein segment capable of flipping is highly protein-specific. It ranges from a few dozen residues (a single helix and an adjacent loop)^31^ to an entire domain of several hundred residues, such as the N6 bundle of LacY. Cardiolipin synthase of *E. coli* flips its folded ∼50–60 kDa catalytic domain across the inner membrane when the cells are depleted of PE or exposed to osmotic down-shock^5^. Therefore, even large domains can flip after the assembly without complete unfolding.

Thus, the biophysical paradox of the post-insertional flip-flop of membrane proteins and of the extensions of the Positive-Inside Rule, such as the Charge Balance Rule, remains unresolved. Its explanation has to account both for the different retention and translocation effects of the charged residues and for the excess of Lys and Arg on the cytoplasmic side of biological membranes.

In this work we investigate the mechanism of the LacY flipping by umbrella sampling with coarse-grained and all-atom constant-pH molecular dynamics simulations. We computed the free energy of the rotation of the N-terminal domain of LacY relative to its C-terminal domain in POPG and POPE membranes. Along this pathway we analyzed the deformation of the membrane and the changes of protonation of the titratable residues, and compared the results with the experimental data. By combining coarse-grained and atomistic simulations, we provide the first verification of a thermodynamic probabilistic model of post-insertional membrane protein flipping driven by transient lipid–protein interactions in accordance with the Positive-Inside Rule.

## Methods

### Key assumptions

Our model is based on the following assumptions, which are necessary to make the problem computationally tractable and grounded on solid experimental evidence. LacY was used as a model flip-flopping protein, since most of the experimental data on the post-insertional rearrangements of TMDs were obtained with this protein, so the simulation results can be compared with the experiments directly.

1. The switching of LacY between the two opposite topologies follows the increase or the decrease of the PE content in a dose-dependent manner, both in vivo after the assembly^1^ and in proteoliposomes after the reconstitution^3^. No other cellular factors are required, so the switching is driven by the change of the lipid composition alone.
2. The N-domain rotates as a whole relative to the C-domain, rather than unfolds and refolds in the inverted orientation or inverts one helix at a time. This agrees with the experimental observations that the whole N-terminal bundle is inverted at once^1^ and that its stable structural segments are the same in the native and the inverted states^23,26^.
3. The C-domain remains folded and keeps its orientation in the membrane, and helix VII remains in the C-terminal bundle. The exposure of helix VII to the periplasm, which is suggested by the experiments^1,23^, is not considered due to the lack of direct structural evidence. It is based on the accessibility of engineered cysteines in this marginally hydrophobic helix, which are alkylated only at pH 10 in PE-lacking cells^1^. The other data are the mechanical unfolding of LacY from PE-deficient liposomes^23^ and the accessibility measurements in phospholipid-containing detergent micelles^26^.
4. No large changes of the secondary structure occur in either domain. This is enforced by the elastic network within the helical segments (see below).
5. The membrane remains intact, and no pores or other large defects of the bilayer are formed during the rotation.
6. The cytoplasmic linker between helices VI and VII (domain C6 in the notation of Bogdanov et al.^1^; residues 189–210 in our model, which belong to neither domain) remains unstructured and follows the N-domain rotation passively.
7. Pure POPE exerts the same effect on the inversion as the PE-rich POPE:POPG mixtures used in the experiments, although pure PE membranes are not used in the experiments, since PE alone tends to form non-bilayer phases. We employ pure POPE because the slow lateral redistribution of two lipid species around the protein would require much longer sampling.
8. The potential of mean force (PMF) along the rotation angle is sufficient to describe the flipping of the N-domain in different lipid bilayers. Therefore, the PMF of wild-type LacY is computed for the N-domain rotation in the clockwise (cw) and counterclockwise (ccw) directions in POPE and POPG bilayers.

### Construction of the coarse-grained system

The crystal structure of wild-type lactose permease LacY from *Escherichia coli* (PDB ID 2V8N) ^32^ was used as a starting point. The protein consists of two domains connected by a cytoplasmic linker. Residues 7–188 and 211–400 are referred to as the N-domain and the C-domain hereafter.

The protein was converted to the coarse-grained (CG) representation by martinize2 ^33^ using the polarizable Martini 2.2P force field ^34–37^. Elastic networks within the helical segments and between the helices of each domain maintain the folds of the domains, while no elastic bonds connect the two domains (Supporting Information, Section S1). For the constant-pH simulations the titratable residues were represented according to the single-site scheme of Aho *et al.* ^38^.

The protein was embedded into a bilayer of 1-palmitoyl-2-oleoyl-sn-glycero-3-phosphoglycerol (POPG) in a hexagonal periodic box with Insane tool ^39^ with equal numbers of lipids in both monolayers (Supporting Information, Section S1).

Two membrane compositions were studied: pure POPG and pure 1-palmitoyl-2-oleoyl-sn-glycero-3-phosphoethanolamine (POPE). The POPE systems were obtained by changing the CG head group beads of the POPG in place.

### Collective variables and restraints

The rotation of the N-domain relative to the C-domain was described by the CV based on the centers of mass (COM) of several groups of residues. Each domain was split into the “upper” and “lower” halves at the median Z coordinate of its BB beads in the native structure (Z axis is the membrane normal). A residue was assigned to the half according to the position of its BB bead, while the group contains all beads of this residue. The vector from the COM of the lower half to the COM of the upper half of the domain is referred to as the long axis of the domain hereafter. The COMs were computed with the masses of the beads, as in GROMACS.

The CV is the angle φ between the long axes of the domains around the projection of the inter-domain vector onto the membrane plane. The rotation axis lies in the membrane plane by construction. This is important because a rotation axis defined by the 3D inter-domain vector tilts out of the membrane plane as soon as the COMs of the domains are at different depths in the membrane. Then the same value of the angle corresponds to different orientations of the N-domain relative to the bilayer.

The studied range of angles extends from −217° to +217°. The protein is asymmetric, so the states at the opposite ends of this range are physically different, and the CV cannot be treated as periodic.

The umbrella sampling method ^40^ was used. 160 umbrella windows were placed uniformly between −217° and +217° with the spacing of ∼2.73°. The 128 central windows between ±175° use the direct form of φ, while 16 windows at each end use the inverted form. The force constant of the umbrella potential was 10000 kJ mol⁻¹ rad⁻² in all windows. Three additional restraints, which keep the orientation of the C-domain, the position of the N-domain in the membrane and the lateral distance between the domains, were applied in the first CG stages and removed one by one later (Supporting Information, Section S2).

### CG simulations

The initial structures for the umbrella windows were obtained by steered rotation of the N-domain. Three independent rotations in each direction gave three replicas of all 160 windows (Supporting Information, Section S3).

The production simulations were performed in six stages, which differ by the set of restraints. The restraints were removed one by one, and each stage was started from the last frame of the previous stage. In this way the system is relaxed gradually, and the effect of each restraint on the free energy of rotation can be assessed separately. At stage 1 (500 ns) all restraints were applied, and the Z coordinates of the lipid head groups were restrained in addition. Then the restraints of the lipid head groups (stage 2, 2.5 μs), of the position of the N-domain (stage 3, 500 ns), of the lateral distance between the domains (stage 4, 500 ns), of the tilt of the C-domain (stage 5, 1 μs) and the inter-helical elastic network (stage 6, 1 μs) were removed one by one (Supporting Information, Section S3).

Three replicas of the POPG system were simulated at stages 1–6. The POPE systems were obtained from the last frames of stage 1 of the three POPG replicas, minimized and equilibrated as described above, and simulated at stages 2–6.

The potentials of mean force (PMF) were computed by the umbrella integration method ^41^ with 300 bins over the whole range of the CV. The errors were estimated from five consecutive parts of each window (Supporting Information, Section S4).

The mean charges of the titratable residues were computed from the λ coordinates as *q* = *q*_0_ + ⟨λ⟩(*q*_1_ – *q*_0_), where q₀ and q₁ are the charges of the residue at λ = 0 and λ = 1, over the last 500 ns of each window at stage 6 and averaged over three replicas. The internal deformation of the domains, the density of the lipid head groups, the protonation and the environment of the titratable residues and the structures of the inverted states were analyzed as described in Section S4 of the Supporting Information. Structures were visualized with molar_vis (https://github.com/yesint/molar_vis), which is based on the MolAR molecular modeling library ^42^, which was also used for trajectory analysis.

### Conversion to the all-atom representation

The all-atom (AA) systems were constructed from the CG structures at the end of stage 5, which are the starting structures of stage 6. These structures still contain the inter-helical elastic network, so the possible artifacts of the CG model without this network are not transferred to the AA level. For each window one of the three CG replicas was selected such that the structures in the neighboring windows are as similar as possible (Supporting Information, Section S5). The CG structures were converted to AA with CG2AT2 ^43^ using the CHARMM36m force field for the protein ^44^, the CHARMM36 force field for lipids ^45^ and the TIP3P water model ^46^.

The titratable residues were converted to their constant-pH variants (ASPT, GLUT, HSPT, ARGT and LYST) of the CHARMM36m force field ^47^, which contain the titratable hydrogen atoms explicitly. In contrast to the CG model, all aspartate, glutamate, histidine, arginine and lysine residues were titrated, and no elastic network was used.

### AA simulations

In production simulations only the umbrella potential was applied, without any other restraints. These conditions correspond to the last CG stages, except for the elastic network, which is absent completely. After energy minimization and equilibration, each window was simulated for 500 ns, and the windows from −217° to +90° were extended to 1 μs. Hydrogen mass repartitioning was used after the first 74–175 ns of each window (Supporting Information, Section S6).

### Technical details

All simulations were performed in GROMACS 2026.1 ^48^ with the λ-dynamics constant-pH method ^38,47^, which was ported by us to this version of GROMACS^49^. All simulations were performed in the NPT ensemble at the pressure of 1 bar maintained by the stochastic cell rescaling barostat ^50^ with semi-isotropic pressure coupling. The velocity rescale thermostat ^51^ was used. The Verlet cutoff scheme was used. See Section S7 of the Supporting Information for detailed simulation parameters.

## Results

### Effect of the restraints on the free energy of rotation

The PMFs of the N-domain rotation in the CG simulations at all stages are shown in Figure 1. All PMFs are given relative to the native orientation (φ = 0). In all stages and in both membranes the native orientation is in a broad minimum between −25° and +5°, and the free energy of all other orientations is higher. The rotation towards positive φ, which is referred to as clockwise (cw) rotation hereafter, is more costly than the counterclockwise (ccw) rotation towards negative φ. The barrier near +95° is 1.4–2.5 times higher than the barrier near −80° in all stages.

**Figure 1.**
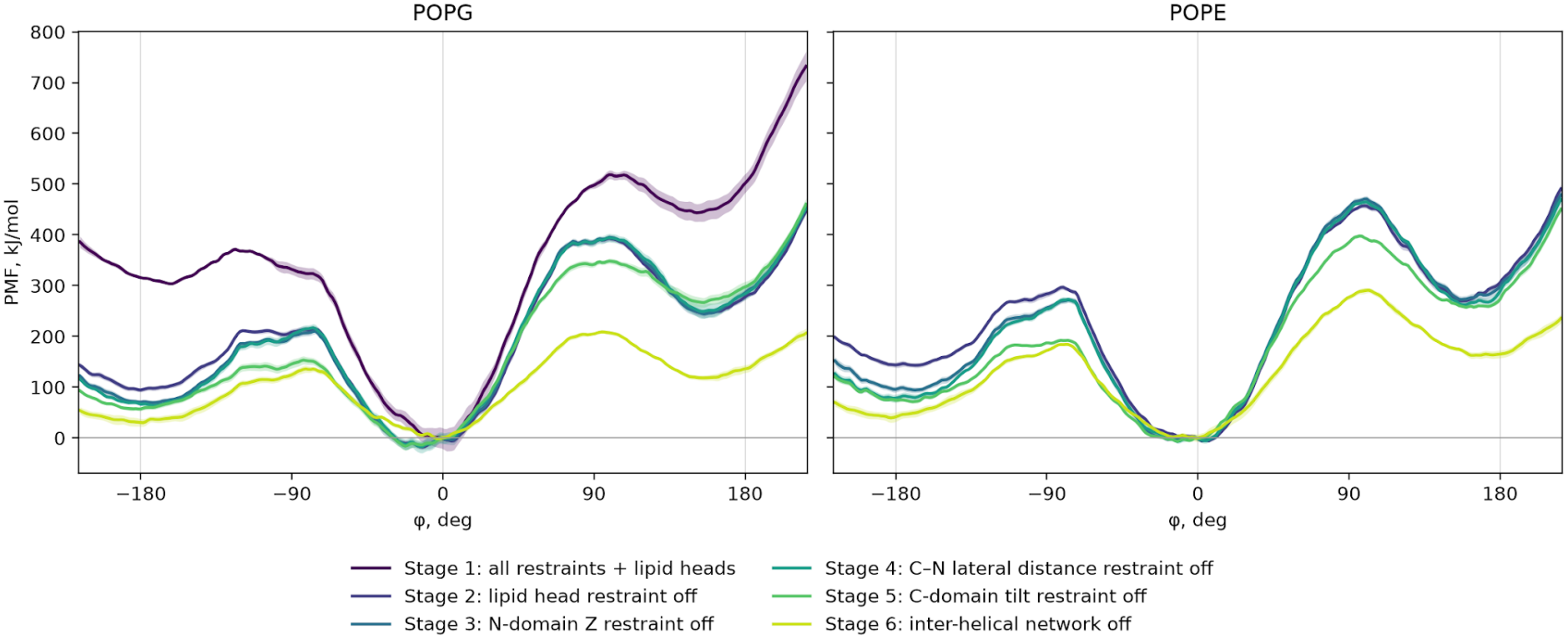
PMFs of the N-domain rotation in the CG simulations at successive stages of the removal of restraints in POPG (left) and POPE (right). The PMFs are set to zero at φ = 0. The shaded areas show the errors.

The removal of the restraints of the lipid head groups at stage 2 has the largest effect. In the POPG system the free energy at φ = −180° decreased from 316 to 94 kJ/mol and at φ = +180° from 502 to 278 kJ/mol. The restraints keep the phosphate groups at their initial depth, so the bilayer cannot deform around the rotated N-domain, which increases the free energy of all rotated states. The removal of the restraints of the Z position of the N-domain (stage 3) and of the lateral distance between the domains (stage 4) changed the PMFs by less than 30 kJ/mol in POPG and by less than 50 kJ/mol in POPE. The removal of the restraint of the tilt of the C-domain (stage 5) decreased the barrier near −80° from 203 to 153 kJ/mol in POPG and from 254 to 192 kJ/mol in POPE.

The removal of the inter-helical elastic network at stage 6 decreased the PMFs further. The largest change is in the cw branch, where the barrier near +95° decreased from 347 to 209 kJ/mol in POPG and from 398 to 290 kJ/mol in POPE. Without the inter-helical network the N-domain can deform under rotation, so a part of this decrease may come from the deformation of the domain rather than from its rotation as a rigid body. The extent of this deformation is analyzed below.

### Free energy profiles of the relaxed system

At stage 6 only the umbrella potential is applied, so the system is relaxed as far as possible in our setup. The PMFs of this stage are shown in Figure 2. In both membranes the global minimum corresponds to the native orientation. The PMFs contain barriers near −80° and +95° and local minima near −180° and +160°, which correspond to the inverted orientations of the N-domain. In POPG these minima are 30 ± 8 and 118 ± 5 kJ/mol above the native state, and in POPE they are 40 ± 9 and 163 ± 6 kJ/mol above it. The barriers are 136 and 209 kJ/mol in POPG and 184 and 291 kJ/mol in POPE in the ccw and cw directions, respectively. Both the barrier and the inverted state are lower in the ccw direction, so the inversion of the N-domain through rotation in this direction is preferable in both membranes.

**Figure 2.**
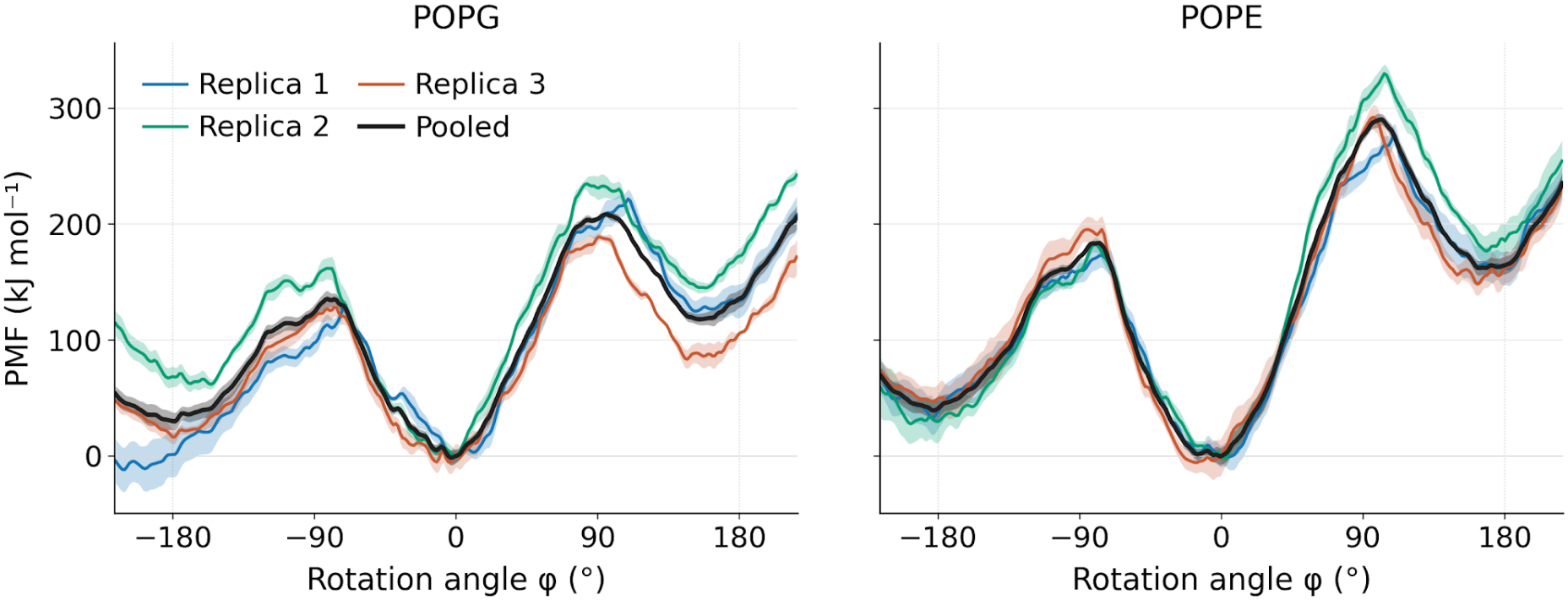
PMFs of the N-domain rotation in the CG simulations at stage 6 in POPG (left) and POPE (right). Colored lines show the individual replicas, black lines show the PMFs of the pooled data. The PMFs are set to zero at φ = 0. The shaded areas show the errors.

The individual replicas reproduce the shape of the PMFs, but differ quantitatively (Figure 2). In POPG the minimum near −180° varies from −11 to 62 kJ/mol between the replicas, and the barrier near +95° varies from 189 to 235 kJ/mol. In POPE the replicas agree better: the minimum near −180° varies from 27 to 48 kJ/mol and the barrier near +95° from 278 to 329 kJ/mol. These differences exceed the errors estimated within each replica. This means that the rotation angle does not describe all slow rearrangements of the system, and the replicas remain in different states at the same angle during 1 μs of sampling. Therefore, the pooled PMFs should be considered as an average over these states rather than as converged equilibrium profiles.

The PMFs in POPE are higher than in POPG at all angles outside the region between −40° and +40° (Figure 2). The barriers in POPE are higher by 48 kJ/mol in the ccw direction and by 82 kJ/mol in the cw direction, and the inverted state near +160° is less favorable by 45 kJ/mol. The same order is observed in all replicas. Thus POPE increases the resistance of LacY to the N-domain inversion, which agrees qualitatively with the experimental observation that PE stabilizes the native topology of LacY ^23^. A quantitative comparison is not possible, since the experiments were performed in the POPE:POPG 3:1 mixture, while pure lipids were used in this work.

### Structural changes and deformation of the membrane

Representative structures of the POPG system in five windows are shown in Figure 3. In the initial structures, which were obtained by steered rotation with restrained lipid head groups, the phosphate groups form two flat layers around the protein in all orientations (Figure 3A). Between φ = ±90° and ±110° the long axis of the N-domain is nearly parallel to the membrane plane, and near ±217° the N-domain is inverted relative to the C-domain. After the removal of the restraints the phosphate groups are redistributed around the rotated N-domain and approach its charged residues, while both domains keep their helical folds and form compact bundles in all orientations (Figure 3B).

**Figure 3.**
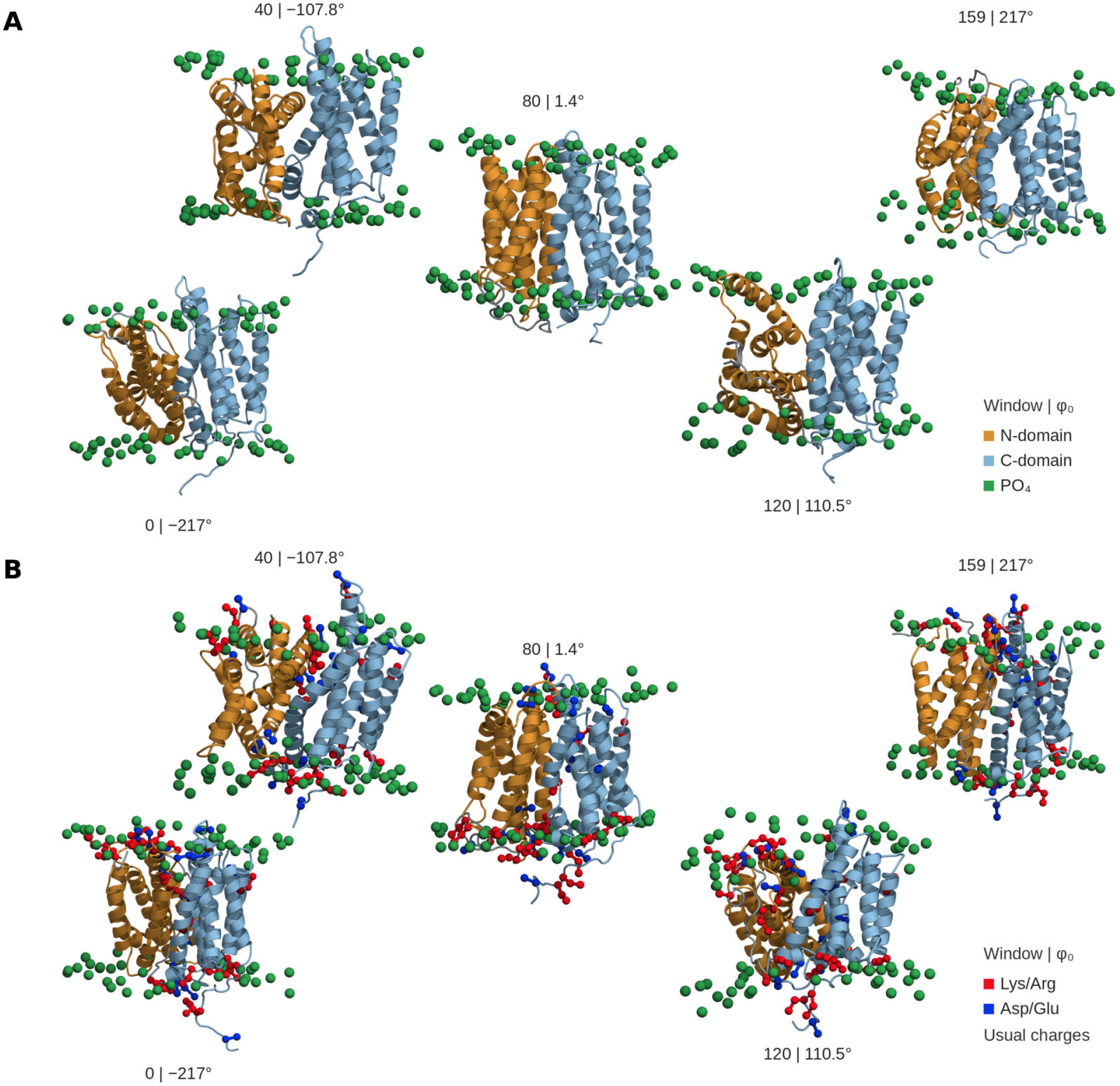
Structures of the POPG system in the windows with φ = −217°, −108°, 1°, 111° and 217°: initial structures (A) and the end of stage 6 (B). The N-domain is orange, the C-domain is light blue and the phosphate beads of the lipids are green. Lys and Arg are red, Asp and Glu are blue. The periplasm is above the membrane.

The deformation of the membrane is quantified in Figure 4, which shows the change of the density of the phosphate groups along the membrane normal relative to the native orientation. In the rotated states the density at the mean depth of the phosphate groups (about 2 nm from the bilayer center) decreases by more than 30% of the reference peak, while the density above and below this depth increases. The phosphate groups spread over a wider range of depths, because both monolayers bend around the rotated N-domain. These changes are absent between −30° and +20°, where the orientation of the N-domain is close to the native one. The patterns are similar in POPG and POPE, so the geometry of the membrane deformation is determined by the orientation of the protein, while the cost of this deformation depends on the lipid.

**Figure 4.**
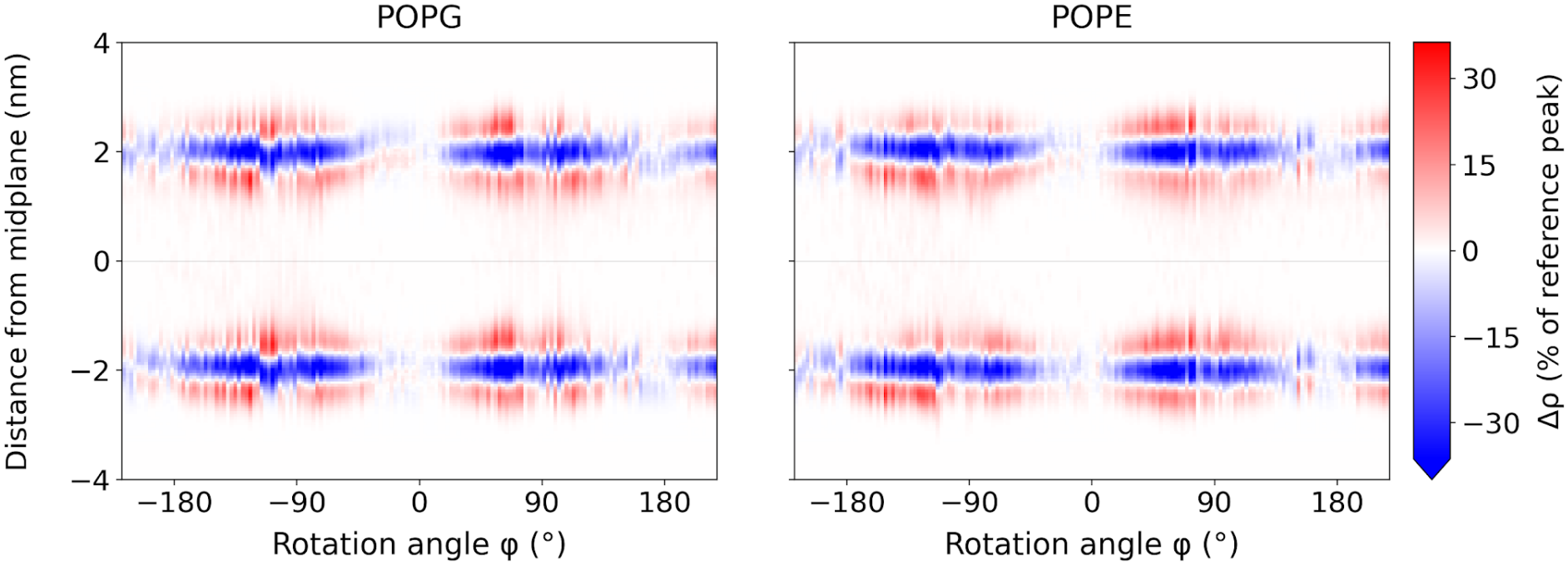
Change of the density of the phosphate beads along the membrane normal at stage 6 relative to the two windows closest to the native orientation in POPG (left) and POPE (right), in percent of the peak density of the reference profile. Red shows enrichment and blue shows depletion.

### Internal deformation of the domains

The RMSD of the domains from their native structure is shown in Figure 5. The RMSD of the C-domain is 0.31 nm on average and does not depend on the rotation angle. The RMSD of the N-domain is the same near the native orientation, but increases in the rotated states up to 0.49 nm in POPG and 0.43 nm in POPE, with the largest values near the barrier in the cw direction. The N-domain deforms moderately under rotation, while the C-domain keeps its structure. This deformation contributes to the decrease of the PMFs after the removal of the inter-helical network at stage 6. At the same time it is not large enough to unfold the domain: the N-domain helices remain packed in a compact bundle in all windows (Figure 3B). The deformation of the N-domain is somewhat larger in POPG than in POPE, which may contribute to the lower barriers in POPG, but the difference is within the variation between the windows.

**Figure 5.**
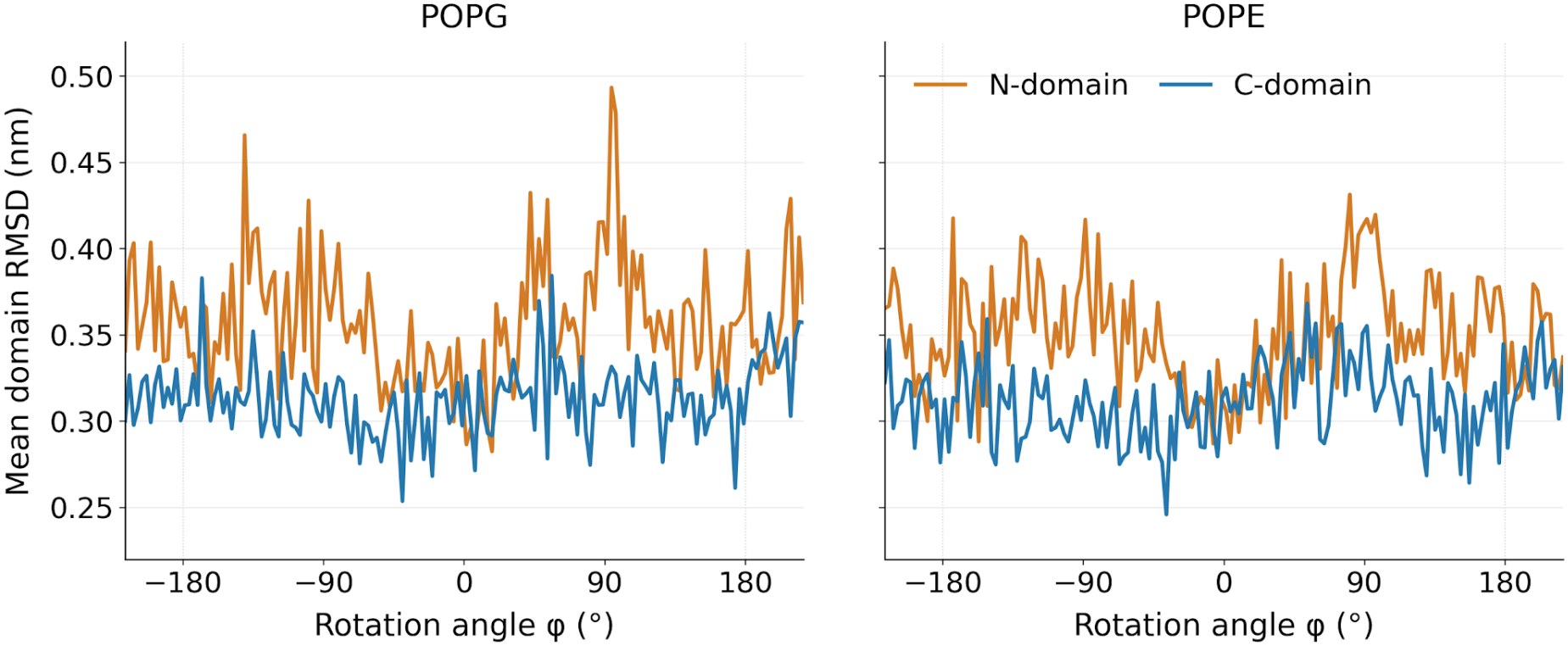
RMSD of the BB beads of the N-domain and the C-domain from the native structure at stage 6 in POPG (left) and POPE (right). Each domain was fitted to its native structure separately. The values are averaged over the last 500 ns of each window and over three replicas.

### Protonation of the titratable residues

The mean charges of the titratable residues with systematic changes of protonation in the native and the horizontal orientations of the N-domain are shown in Figure 6. In the CG simulations Asp36 is fully charged in the native orientation (−0.99 e) and loses about half of its charge in the horizontal orientations (between −0.49 and −0.64 e) in both membranes and in both directions of rotation. In POPG His39 becomes more protonated (from +0.42 e to between +0.67 and +0.78 e), while His322 loses part of its charge in both membranes (from +0.71 e to between +0.46 and +0.56 e). The charges of all other residues change by less than 0.2 e or inconsistently between the replicas.

**Figure 6.**
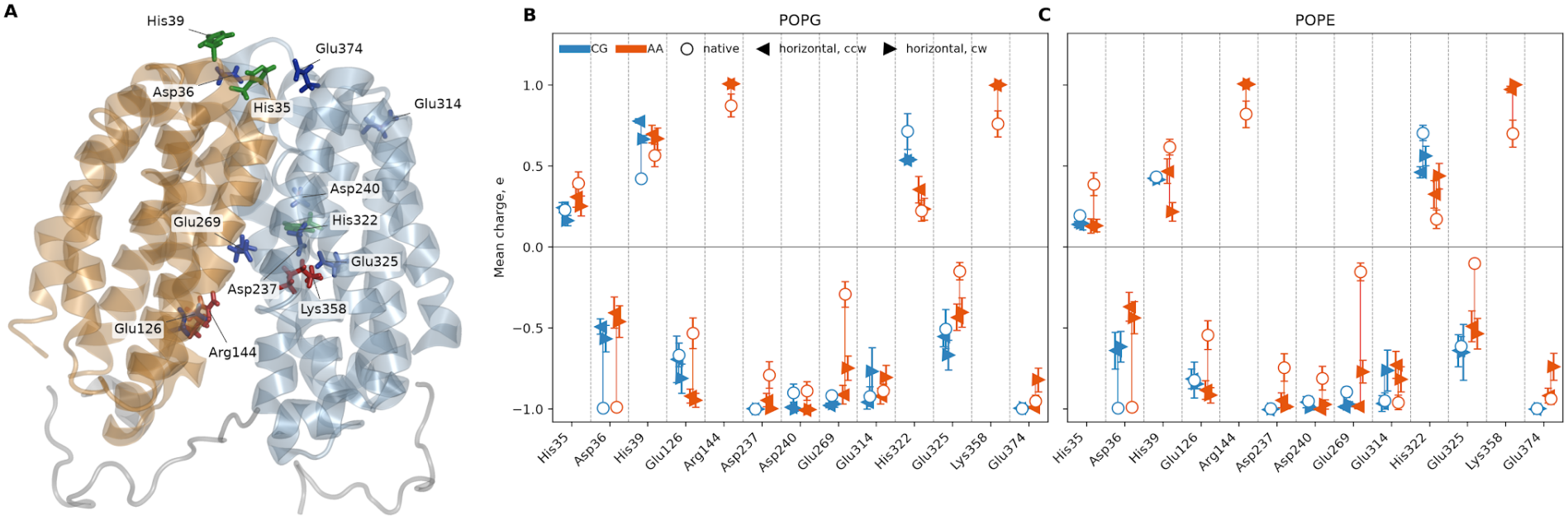
Titratable residues with systematic changes of protonation. (A) Native structure of LacY with these residues. The N-domain is orange, the C-domain is light blue, Asp and Glu are blue, Lys and Arg are red and His is green. The periplasm is above the membrane. (B, C) Mean charge of these residues in the native orientation of the N-domain (open circles) and in the horizontal orientations reached by the ccw (−120° < φ < −60°, left triangles) and cw (60° < φ < 120°, right triangles) rotation in POPG (B) and POPE (C) in the CG (blue) and AA (orange) simulations. The error bars show the standard deviation between the CG replicas and the standard error over the AA windows. Arg and Lys are titrated only in the AA model.

The AA simulations reproduce the neutralization of Asp36, whose charge changes from −0.99 e in the native orientation to between −0.37 and −0.46 e in the horizontal orientations. Several acidic residues show the opposite behavior. They are partially protonated in the native orientation and become more charged in the horizontal orientations: Glu126 and Glu269 change from −0.15…−0.53 e to −0.75…−0.98 e, and Glu325 from −0.10…−0.15 e to −0.40…−0.53 e. Asp237 and Asp240 are charged by 74–89% in the native orientation and become fully charged in the horizontal orientations. Lys358 and Arg144, which are titrated only in the AA model, also become fully charged. Glu126, Glu269 and Glu325 are located at the interface between the domains in the native structure, so their environment changes when the N-domain is rotated. His39 changes in the opposite directions in the CG and AA simulations, and His35 changes only in the AA simulations in POPE. Most of these changes are similar in both directions of rotation and in both membranes.

The CG model reproduces the strongest effect, the neutralization of Asp36, but misses the changes of the residues at the domain interface. Thus the CG model underestimates the changes of protonation, and the AA results are more reliable.

Most of the residues which become more charged in the horizontal orientations of the N-domain in the AA simulations are located in the middle of the membrane. Glu126 and Glu269 are located at the interface between the domains, and Asp237, Asp240 and Lys358 are in helices VII and XI of the C-domain. This is counterintuitive, since the N-domain is rotated through the hydrophobic core of the membrane, and the residues which approach the lipid tails are expected to lose their charge rather than gain it. The charge of a titratable residue in the membrane can be stabilized by water or by the polar head groups of the lipids. Therefore, we computed the numbers of water molecules, of lipid head groups and of carbon atoms of the lipid tails near the charged groups of these residues (Figure 7). The residues which become more charged have no contacts with the lipid tails in any orientation, and the lipid head groups are found near them only rarely (less than 0.6 lipids on average). Instead, the number of water molecules near them increases when the N-domain is horizontal: from 3 to 8–9 for Glu126, from 3–4 to 7–8 for Glu269, from 1 to 3 for Glu325 and from 7 to 8–9 for Asp240. The N-domain rotation opens the interface between the domains, and water enters the space between them. Asp36 behaves in the opposite way. In the horizontal orientations it enters the hydrophobic core of the membrane, where 5–7 carbon atoms of the lipid tails are found near its carboxyl group. The number of water molecules near it decreases from 10–11 to 4–5, and it loses about half of its charge. Thus the residues become more charged when they are exposed to more water and less charged when they enter the membrane, while the lipid head groups play only a minor role.

**Figure 7.**
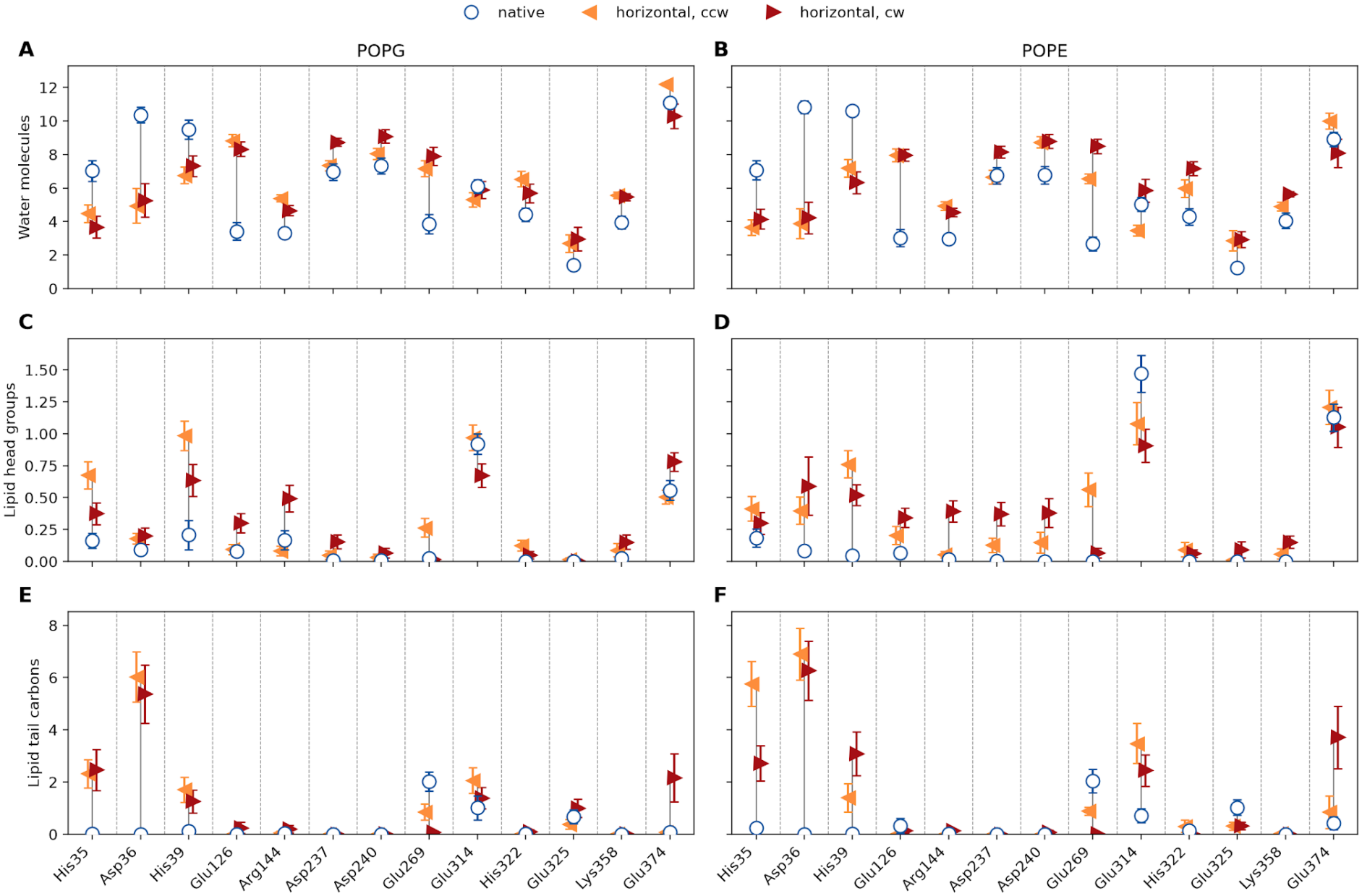
Environment of the titratable residues of Figure 6 in the AA simulations in POPG (A, C, E) and POPE (B, D, F). (A, B) Number of water molecules within 0.45 nm, (C, D) number of lipids with polar head group atoms within 0.5 nm and (E, F) number of carbon atoms of the lipid tails within 0.5 nm of the charged atoms of the side chains in the native orientation of the N-domain (blue open circles) and in the horizontal orientations reached by the ccw (orange left triangles) and cw (dark red right triangles) rotation. The error bars show the standard error over the windows.

### All atom PMFs

The AA PMFs are compared with the CG PMFs of stage 6 in Figure 8. Near the native orientation and in the cw branch the two models give similar profiles: a single high barrier near +100° followed by an inverted state, which is much less stable than the native one. The ccw branch is qualitatively different. In the AA simulations the barrier in this direction is much lower than in CG, and the inverted state near −190° becomes the global minimum, while in CG it remains less stable than the native state. Therefore, the AA model makes the inversion in the ccw direction both easier and thermodynamically favorable. The effect of the lipids is the same in both models, and the barriers are higher in POPE than in POPG.

**Figure 8.**
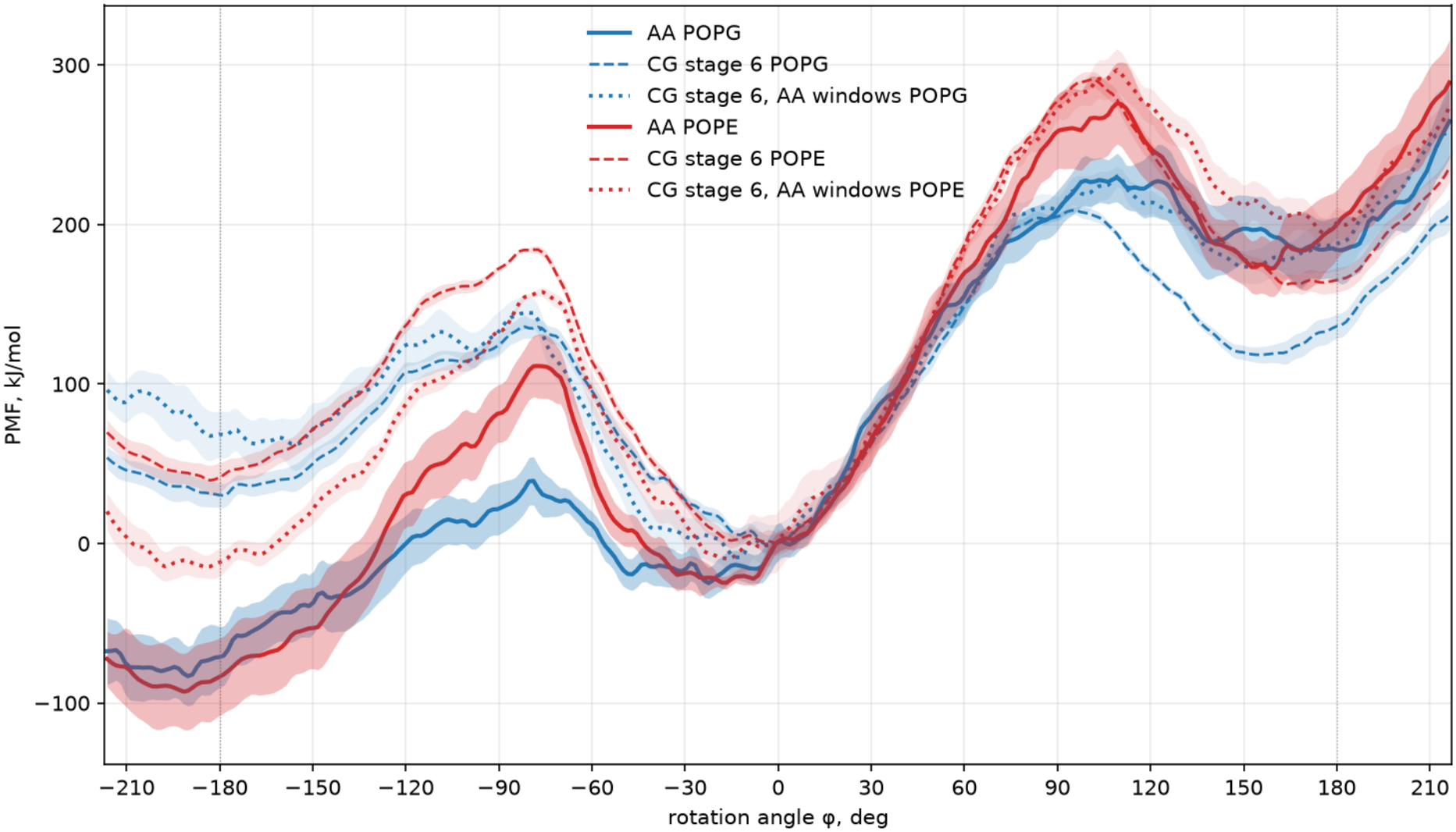
PMFs of the N-domain rotation in the AA simulations (solid lines) and in the CG simulations at stage 6 over all replicas (dashed lines) and over the same windows as the AA simulations (dotted lines) in POPG (blue) and POPE (red). The PMFs are set to zero at φ = 0. The shaded areas show the errors.

### Characterization of the inverted protein states

We compared the inverted states reached by the rotation in the ccw and cw directions in all simulated replicas. The inverted structure energy wells of the PMFs are wide, and the windows near their bottoms contain a broad ensemble of inverted conformations. Within ±13.6° of the bottom of the well the RMSD of the N-domain after the fit of the C-domain is 0.3–2.7 nm (median 0.7–0.9 nm) between the windows of the same replica and 0.3–2.9 nm (median 0.8–1.4 nm) between different replicas. The ensembles are broader in the ccw direction (RMSD up to 2.0–2.9 nm) than in the cw direction (up to 1.3–1.8 nm). The fluctuations within one window are much smaller (0.1–0.3 nm), so the ensemble consists of distinct conformations, which do not convert into each other during the simulations.

The windows with the most similar structures of the three replicas (Supporting Information, Section S4) are located from −192° to −182° in the ccw direction and from 154° to 162° in the cw direction. The RMSD of the N-domain between these structures is 0.25–0.89 nm (Figure 9). The RMSD of the N-domain between the two directions (0.7–0.9 nm on average) is only somewhat larger than within one direction (0.5–0.6 nm).

**Figure 9.**
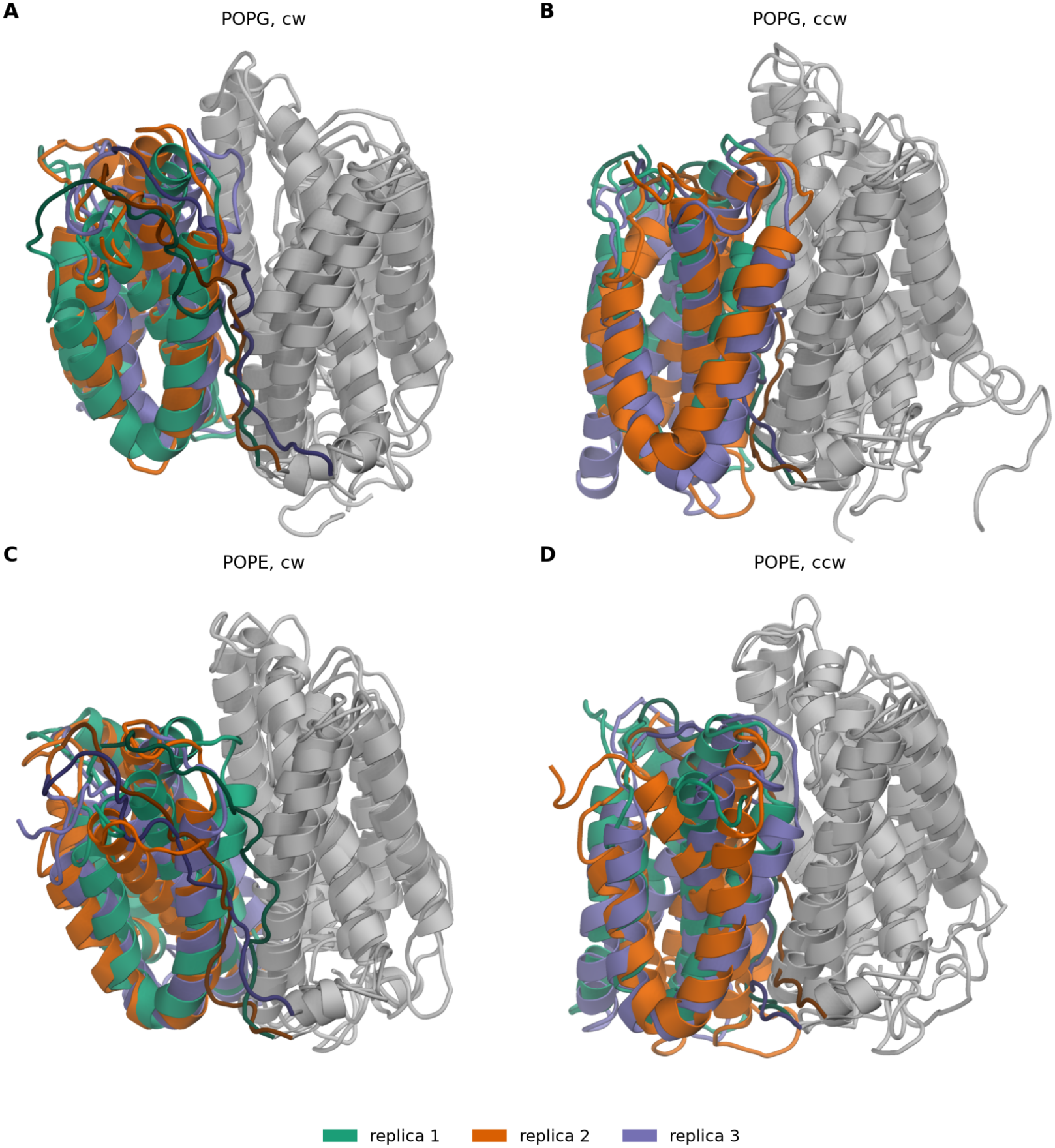
Inverted states of LacY in the CG simulations at stage 6 after the rotation in the cw and ccw directions in POPG (A, B) and POPE (C, D). In each panel the structures of the three replicas with the most similar N-domains near the bottom of the inverted well are superposed by the C-domain (gray). The N-domain is colored by replica, and loop C6 between the domains is shown in a darker shade of the same color. The membrane normal is vertical.

The main structural difference between the directions of rotation is the position of the cytoplasmic loop C6 connecting the domains (residues 189–210). After the cw rotation the loop runs along the surface of the C-domain to the cytoplasmic side, while after the ccw rotation it is packed between the domains (Figure 9). The RMSD of the loop between the two directions is 2.0–2.3 nm on average, while it is 0.6–0.7 nm between the replicas in the same direction of rotation.

In order to characterize the whole ensemble of the inverted states without the selection of individual windows, we analyzed all frames of the three windows at the bottom of each inverted well in all replicas (22 536 frames, Supporting Information, Section S4). The t-SNE map of these frames, which is based on the positions of the N-domain helices relative to the C-domain, consists of separate compact groups of points (Figure 10A). Each group corresponds to one window. The clustering of the frames gives 31 clusters: 27 of them contain the frames of one window, and the other four contain two or three windows of the same direction of rotation. Each window keeps its conformation during 500 ns, and there are no larger groups of similar conformations. No cluster contains the windows of both directions, and the cw and ccw windows occupy mostly different parts of the map, while the windows in POPG and POPE are mixed.

**Figure 10.**
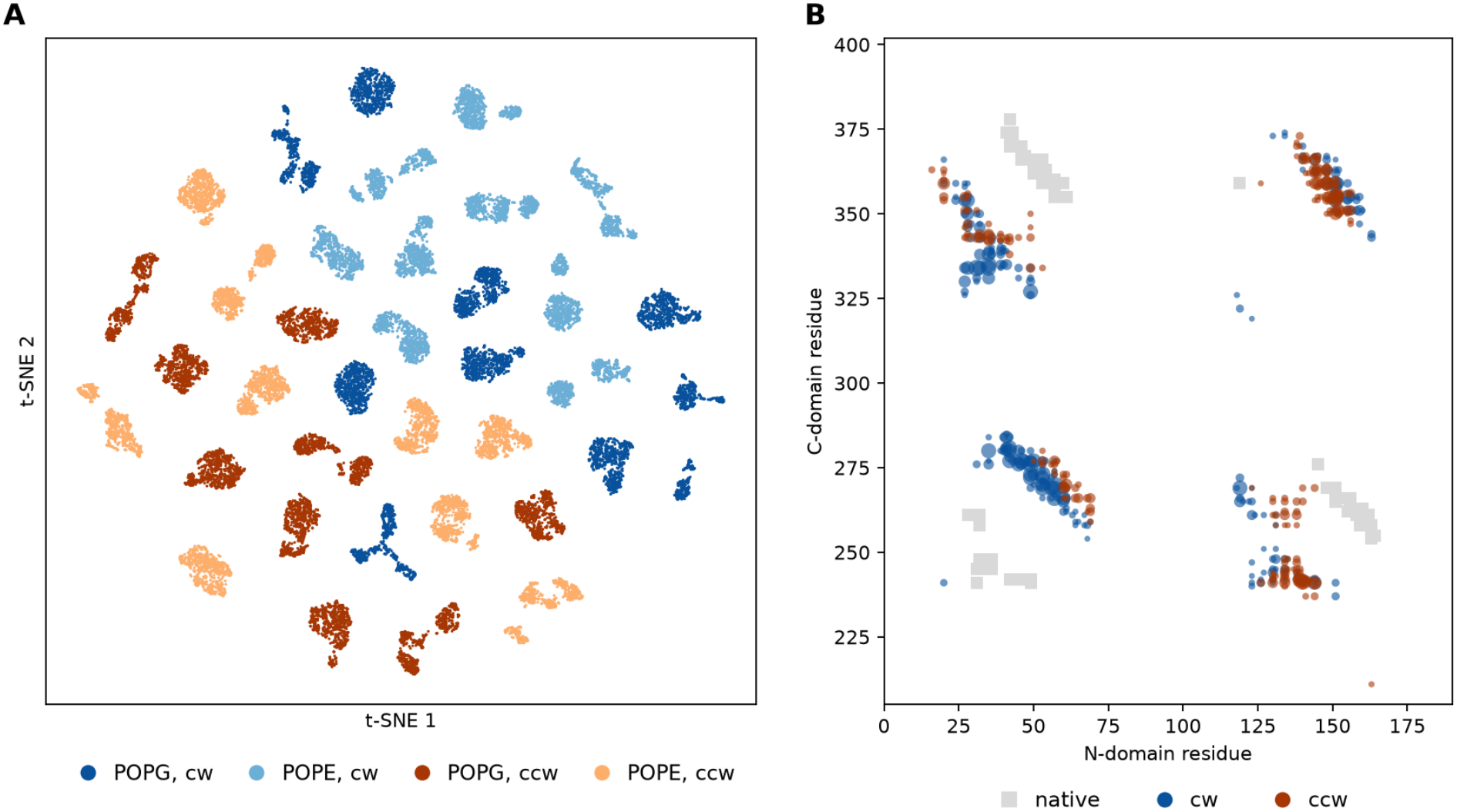
Ensemble of the inverted states of LacY in the CG simulations. (A) t-SNE map of all frames of the three windows at the bottom of the inverted wells in all replicas, colored by the direction of rotation and the membrane composition. (B) Residue contact map between the N- and C-domains for all cw (blue) and all ccw (orange) frames; the size of the dots shows the probability of the contact, and gray squares show the contacts in native domain orientation.

None of the 71 native contacts between the domains remains in the inverted states (Figure 10B). The new contacts are formed between residues 20–70 of the N-domain and residues 325–360 and 255–285 of the C-domain, and between residues 120–165 of the N-domain and residues 340–375 and 237–275 of the C-domain. The directions of rotation differ mostly by the contacts of residues 20–70 of the N-domain. In the cw states these residues form 21 contacts with residues 325–360 and 31 contacts with residues 255–285 on average, while in the ccw states they form only 11 and 8 contacts. The contacts of residues 120–165 of the N-domain are similar in both directions (19 and 14 contacts in the cw states, 20 and 17 in the ccw states).

Thus the inverted state is not a single structure but an ensemble of distinct conformations, which do not convert into each other on the time scale of our simulations. The states reached in the opposite directions differ by the arrangement of loop C6 and by the pattern of the contacts between the domains, while the conformations in POPG and POPE are similar.

## Discussion

To our knowledge, this work is the first attempt to compute the free energy pathway of the post-translational topological inversion of a membrane protein domain. The lipid-dependent inversion of the N-terminal half of LacY is well documented experimentally ^1,23^, but the free energy of this process, the role of the lipids and the structure of the inverted state remain unknown.

There are several reasons why such calculations were not attempted before. The inversion requires the rotation of a bundle of six transmembrane helices together with its flanking charged loops through the hydrophobic core of the membrane. Because of the high energetic barrier, this process is too slow for unbiased simulations at any resolution.

The structure of the inverted LacY state is not known, so the pathway cannot be defined by its end points. The rotation is coupled to other slow processes: the deformation of the membrane around the rotated domain, the change of the contacts between the domains, the internal deformation of the domains and the change of protonation of the residues which enter the membrane (Figures 3–6). These processes have to relax in each state along the pathway, which requires long sampling in each umbrella window. Finally, the protonation states of the titratable residues cannot be fixed in advance, because their environment changes along the pathway. Therefore, constant-pH simulations are required, and they increase the computational cost further.

We used a pragmatic approach to this problem. The inversion was described by a single CV, the rotation angle of the N-domain relative to the C-domain around an axis in the membrane plane. This CV corresponds directly to the experimental model, in which the N-terminal bundle is inverted as a whole relative to the C-terminal bundle^1^. The CG model with constant-pH λ-dynamics allowed us to simulate 160 windows in three replicas for several microseconds each, which is not feasible at the AA level. The restraints, which were needed to obtain a continuous set of initial structures, were removed one by one, so their influence on the PMFs was assessed directly. The CG results were then tested by AA simulations started from the relaxed CG structures. The PMF along a single CV gives only an upper estimate of the barrier for the chosen mechanism, since the other slow degrees of freedom may be not fully relaxed (Figure 2). Alternative mechanisms, such as the transfer of helix VII out of the membrane^23^, are not described by our CV. Nevertheless, this approach gives the first quantitative estimate of the barriers of inversion and the structures along its pathway, which can be tested experimentally.

The barrier of the inversion in the ccw direction in POPG is surprisingly small. It is 136 kJ/mol in the CG simulations and only 39 ± 15 kJ/mol in the AA simulations. The rotation moves the charged loops of the N-domain through the membrane, so a much higher barrier could be expected. The barrier is decreased by the deformation of the membrane, which bends around the rotated domain and keeps the lipid head groups close to its charged residues (Figure 4), and by the neutralization of Asp36 (Figure 6). A small barrier is consistent with the experimental observation that the inversion is reversed rapidly when PE is introduced into the membrane after the assembly of LacY ^1,3,4,7^.

The protonation changes observed in the AA simulations suggest an explanation of two mutations, which prevent the inversion of LacY in membranes without PE. The substitutions E126Q and D240I remove the titratable groups of Glu126 and Asp240, and the N-terminal half of LacY is not inverted in these mutants ^1^. Glu126 is located at the interface between the domains, and Asp240 is located inside the C-terminal domain in helix VII in the middle of the membrane, where it forms a salt bridge with Lys319^1^. In our AA simulations both residues are hydrated in all orientations of the N-domain and have no contacts with the lipid tails, and the lipid head groups are rarely found near them (Figure 7). Their charge follows the amount of water around them. In the native orientation Glu126 is partially shielded from water by the N-domain (3 water molecules within 0.45 nm of its carboxyl oxygens) and is protonated by half (−0.53 e), while Asp240 is charged by 80–90%. When the N-domain is horizontal, the interface between the domains opens, the number of water molecules near Glu126 increases to 8–9 and near Asp240 from 7 to 8–9, and both residues become fully charged. Asp36 behaves in the opposite way: in the horizontal orientations it enters the hydrophobic core of the membrane, loses half of its water and becomes partially neutral. Each acidic residue adapts its protonation state to its environment, and this adaptation decreases the free energy of the states in which the environment changes. Glu126 and Asp240 gain the solvation free energy of a full charge in the rotated states. Gln and Ile cannot be charged, so in the mutants this gain is absent, and the rotated states become less favorable relative to the native state. In addition, Ile is hydrophobic, so the exposure of residue 240 to the water in the opened interface costs free energy. Thus the mutations are expected to increase the barrier of the inversion, which agrees with the absence of the inversion in these mutants. Asp237 and its salt bridge partner Lys358 are also exposed to more water and become fully charged in the rotated states, so the same argument applies to them. The charged residues and the low hydrophobicity of helix VII make it the weakest structural part (an “Achilles’ heel”) of LacY with respect to folding and topology^23,52^. In PG membranes without PE the largest structural changes of LacY occur in helices VI and VII and in the loop between them, and it was proposed that PE decreases the electrostatic repulsion between Asp237, Asp240 and the anionic lipids^23,52^. In our simulations these two residues remain charged and bring water into this region when the N-domain rotates, which can explain how topological flexibility of helix VII is used during the inversion. Simulations of the mutants are required to test this interpretation directly.

The experimental data allow a semi-quantitative comparison with our results. Serdiuk et al. observed that 95% of LacY molecules are in the native state in POPE:POPG 3:1 membranes, while in POPG the native and the perturbed states are populated almost equally (47% and 53%)^23^. If these populations are at equilibrium, the free energy of the inverted state relative to the native one is about +7 kJ/mol in POPE:POPG and about 0 kJ/mol in POPG at 298 K. PE increases the free energy of the inverted state by about 7 kJ/mol.

The experiments measure the populations of the states, but not the rate of the inversion, while the barriers determine only the rate. Thus the barriers can be compared with the experiments only if the observed populations are not at equilibrium. This is possible, since the inversion is slow, and the fraction of the inverted molecules in the experiments can be limited by the rate of the inversion rather than by the equilibrium. In this case a higher barrier gives a smaller fraction of the inverted molecules, as observed in the presence of PE. In our simulations the barriers in POPE are higher than in POPG by 48 and 82 kJ/mol in the ccw and cw directions in the CG simulations and by 72 kJ/mol in the ccw direction in the AA simulations. In the CG simulations the barriers are higher in POPE in each of the three replicas. In contrast, the depths of the minima of the inverted state, which determine the equilibrium populations, do not follow the experimental trend. In the CG simulations the inverted state near −180° is 30 ± 8 kJ/mol above the native state in POPG and 40 ± 9 kJ/mol above it in POPE. The difference of 10 kJ/mol has the same sign as in the experiments, but it is within the errors and much smaller than the spread between the replicas (73 kJ/mol in POPG). In the AA simulations the inverted state is 78 and 92 kJ/mol below the native state in POPG and POPE, respectively, which doesn’t align with experiments.

There are several possible reasons for this disagreement. First, the experiments were performed in POPE:POPG 3:1 membranes at a lipid-to-protein ratio of 5:1 (w/w), which may shift the equilibrium according to the authors^23,52^, while pure POPE was used in this work to eliminate yet another slowly converging variable. Second, the inverted state in the experiments involves the change of the structure of helices VI and VII and of loop C6 between them^23^, while in our model the N-domain is rotated as a compact bundle and helix VII remains in the C-terminal domain. The minimum near −180° may therefore correspond to a different state than the one observed in the experiments. Third, the depths of the minima depend on the slow rearrangements which are not described by the CV, as shown by the differences between the replicas (Figure 2). The difference of the barriers between the membranes is larger than their errors and has the same sign in all replicas, while the difference of the well depths is not. Finally, the AA simulations are very hard to converge completely, and their global minimum is located close to the end of the studied range of angles. For this reason, we consider the effect of the lipids on the barriers as the main result of this work, while the relative stability of the inverted state requires further work.

Our results can also be compared with the general models of the role of the charged residues in membrane protein topology. The extramembrane domain (EMD) of LacY often contains conserved residues of opposite charge, which have different retention and translocation effects (for example, Asp68, Lys69, Arg73 and Lys74 in the cytoplasmic loop C2 and Glu130, Lys131, Arg134, Arg135, Glu139 and Arg142 in loop C4). The Positive-Inside Rule is a statistical trend: in many membrane proteins the cytoplasmic segments are more positively charged than the periplasmic ones. It does not explain how the negative and positive charges contribute to the establishment of topology and its transmembrane dynamics.

According to the hypothesis of Krishtalik and Cramer^53^, the low dielectric constant of the membrane interior and the pKa values of the ionizable residues determine the final orientation of membrane proteins. Asp and Glu, which are ionized at physiological pH, have to be protonated in the hydrophobic core of the bilayer, otherwise the energy cost of their transfer into the membrane is too high. The neutral Asp and Glu residues then allow the translocation of the EMD across the membrane. Lys and Arg cannot lose their protons because of their high pKa values, so they remain charged and cannot cross the membrane. Therefore, the net positive charge of the EMD increases and keeps it in the cytoplasm.

However, most experimental results for LacY agree with the Charge Balance Rule, in which the ionized Asp and Glu residues promote the flipping. Recent simulations showed how a charged residue can cross the membrane. A charged Glu residue in the middle of a transmembrane helix decreases the barrier of the helix translocation from 12.1 to 5.4 kcal/mol, because water enters the bilayer around the charge and decreases the energy cost of its transfer^54^. In our simulations the protonation of each acidic residue depends on the water around it. Asp36 enters the hydrophobic core of the membrane in the horizontal orientations of the N-domain, loses half of its water and becomes partially neutral, as Krishtalik and Cramer proposed. Glu126, Asp237 and Asp240 stay hydrated in all orientations. When the N-domain rotates, the interface between the domains opens, these residues get more water and become fully charged. Glu269 and Glu325 at the same interface also become more charged (Figures 6 and 7). Therefore, both mechanisms are present in LacY: the acidic residues which enter the dry membrane core are neutralized, and the acidic residues which stay in water become more charged. Both effects decrease the free energy of the rotated states. Lys and Arg have high pKa values^29^. In the AA simulations, where they are titrated, no Lys or Arg residue loses its charge in the rotated states. Lys358 and Arg144 become fully charged in the horizontal orientations, and the other basic residues do not change systematically (Figure 6). The basic residues therefore remain charged during the whole rotation and can act as retention signals, as the Positive-Inside Rule assumes.

### Limitations

The major limitation of the current methodology is the sampling of the slow degrees of freedom orthogonal to the CV. The inverted states sampled in different windows and replicas do not convert into each other during 500 ns (Figure 10), while ideally the ensembles sampled in the adjacent windows and in different replicas should overlap. Each window samples only one of many possible conformations, which is selected during the preparation of the windows, and this contributes to the large differences between the replicas (Figure 2). The standard solution of this problem is umbrella sampling with replica exchange between the adjacent windows. It cannot be used in our setup, because the arrangement of the lipids around the protein is different in each window, so the potential energies of the systems in the adjacent windows are very different and the exchanges would be rejected. Such protocols are also less flexible with respect to the computational resources, since they require large multi-node simulations of all windows at once instead of independent simulations of individual windows, which is not feasible with our heterogeneous computational infrastructure. In the future we plan to apply multicanonical MD and umbrella sampling with replica exchange to this system, and the present study is a proof of concept.

Other limitations of this work are the following. The CV treats the N-domain as a compact bundle, which rotates as a whole, and the elastic networks of the CG model keep the folds of both domains. Therefore, the mechanisms which involve the partial unfolding of the domains or the transfer of helix VII out of the membrane are not sampled. The CG model reproduces the neutralization of Asp36 in the membrane, but misses most of the changes of protonation of the residues at the interface between the domains, which are observed in the AA simulations (Figure 6). The simulations do not include the transmembrane electrical potential of the inner membrane of *E. coli*, which is about −140 mV (negative inside)^55^ and affects the translocation of charged residues across the membrane^56^. The transfer of one elementary charge across the whole membrane against this potential costs about 13.5 kJ/mol, so the potential can change the PMFs significantly when several charged residues cross the membrane. Finally, the AA simulations are shorter than the CG ones, were performed in one replica and were started from the backmapped CG structures, so they inherit the arrangement of the lipids and the conformations of the protein from the CG model.

Despite these shortcomings, our study demonstrates that the combination of CG and AA MD simulations provides testable hypotheses and quantitative estimates of potential flipping mechanisms of LacY.

## Data and Software Availability

The starting structures, the topologies and the parameter files of all umbrella windows are available in Zenodo at https://doi.org/10.5281/zenodo.25094288. The archive also contains the time series of the pull coordinates of all production CG and AA simulations, and the project-specific patches for CG2AT2^43^ used in this work. The trajectories are not deposited because of their large size. The constant-pH version of GROMACS 2026.1 is available at https://github.com/yesint/gromacs_cph_neo^49^. The PMFs were computed with the umbr_int program, which is available at https://github.com/yesint/umbr_int^57^.

## Supporting Information

The following Supporting Information is available free of charge.

- Details of the CG model and systems, the collective variable and the restraints, the CG simulation protocol, the analysis, the conversion to the all-atom representation, the AA simulation protocol and the simulation parameters; composition of the CG and AA systems (Tables S1 and S2) (PDF)

## Author Contributions

S.Y.: conceptualization, methodology, software, investigation, formal analysis, visualization, funding acquisition, writing – original draft. Z.J.: investigation. M.B.: conceptualization, funding acquisition, writing – review and editing.

## Acknowledgments

This work was supported by the Ministry of Education, Youth and Sports of the Czech Republic (MŠMT) within the INTER-EXCELLENCE II Programme, project LUAUS25113. We acknowledge VSB – Technical University of Ostrava, IT4Innovations National Supercomputing Center, Czech Republic, for awarding this project (OPEN-34-47) access to the LUMI supercomputer, owned by the EuroHPC Joint Undertaking, hosted by CSC (Finland) and the LUMI consortium through the Ministry of Education, Youth and Sports of the Czech Republic through the e-INFRA CZ (grant ID: 90254). Computational resources were provided by the e-INFRA CZ project (ID:90254), supported by the Ministry of Education, Youth and Sports of the Czech Republic. We thank the High Performance Computing group of the Institute of Organic Chemistry and Biochemistry of the Czech Academy of Sciences for access to the Aurum computational cluster. This work was also supported by the National Institute of General Medical Sciences grant R01GM121493-6 to M.B.

Claude Opus 5.5 Large Language Model was used for editing the text of the manuscript and for writing the scripts for system preparation and analysis. The authors checked all text and scripts and take full responsibility for the content of this publication.

