## Supporting Information for "Flipping the unflippable: simulating lipid-dependent topological inversion of lactose permease"


#### Contents


S1. Coarse-grained model and systems
S2. Collective variable and restraints
S3. CG simulation protocol
S4. Analysis
S5. Conversion to the all-atom representation
S6. AA simulation protocol
S7. Simulation parameters
Table S1. Composition of the CG systems
Table S2. Composition of the AA systems
References

### S1. Coarse-grained model and systems

The secondary structure was assigned by DSSP [1]. The structure of each domain was maintained by the elastic network [2] with the force constant of 700 $kJ\ mol^{-1}\ nm^{-2}$, which connects the backbone (BB) beads within the cutoff distance of 0.9 nm. The elastic network was restricted to the helical segments of each domain, which correspond to the residues 7–36, 42–69, 75–101, 104–137 and 143–184 in the N-domain and to the residues 211–251, 254–309, 312–339 and 344–400 in the C-domain. Thus the elastic bonds connect only the beads within the same helical segment, while the loops and the linker remain flexible. No elastic bonds were placed between the domains, so their mutual orientation is not affected by the network.

The network within the helical segments appears to be insufficient under the strong biasing potentials used in umbrella sampling. In our test simulations the helical segments of the N-domain separated from each other and the domain bent at the hinge region when it was rotated far from its native orientation. Such opening of the domain is a slow degree of freedom, which is orthogonal to the collective variable (CV). As a result the same rotation angle is sampled in different internal states of the domain depending on the history of the umbrella window. That is why we added an inter-helical elastic network, which connects the BB beads from different helical segments of the same domain. All pairs of such beads closer than 0.9 nm in the native structure were connected by harmonic bonds with the same force constant of 700 $kJ\ mol^{-1}\ nm^{-2}$ and the equilibrium lengths equal to the native distances. This gives 259 additional bonds in the N-domain and 306 bonds in the C-domain. Together with 946 bonds within the helical segments the elastic network contains 1511 bonds, none of which connect the two domains. The inter-helical network was used in all CG stages except the last one, where its influence on the free energy of rotation was tested (see below).

In Martini 2.2P the charge of the acidic side chains is placed on an additional charged dummy bead. These dummy beads were removed from all aspartate and glutamate residues, and their charge and mass were transferred to the SC1 bead, which titrates between the charges of −1 and 0. In histidine the titrating bead is SC3, which changes its charge between 0 and +1. Arginine and lysine residues were not titrated and kept their charge of +1, since their $pK_a$ values are far above the pH of the simulations. The resulting protein model contains 1127 beads and 21 titratable residues (6 Asp, 11 Glu and 4 His). The net charge of the protein is +7 when all acidic residues are deprotonated and all histidines are neutral.

The large system of 586 POPG lipids was used only for the steered rotation of the N-domain described below. The umbrella sampling simulations were performed in smaller systems, which were obtained by truncation of the large one around the protein. The lateral size of the truncated box was chosen such that the distance between the protein and the box faces is at least 1 nm in all rotational states of the N-domain studied in this work, which gives at least 2 nm between the protein and its periodic images and the hexagonal box vector of 9.35 nm. The numbers of lipids in both monolayers were equal. This is important because the N-domain is rotated through the bilayer, and different numbers of lipids in the monolayers would introduce a systematic bias into the free energy of rotation. The systems were hydrated with 75 water molecules per lipid, which corresponds to about 19 Martini water beads per lipid since each bead represents four water molecules. The polarizable water (PW) model [3] was used. The constant-pH simulations with charge neutrality require buffer particles, which compensate for the changes of the total charge of the titratable residues [4,5]. Thus 26 buffer beads were added to each system. The systems were neutralized with $Na^+$ counter ions.

The POPE systems were obtained from the equilibrated POPG systems by changing the head group of each lipid in place. The glycerol bead of the POPG head group was replaced by the amine bead of POPE, while all other beads of the two Martini lipid topologies are the same. Such a substitution keeps the structure of the bilayer and the position of the protein unchanged. All $Na^+$ ions were removed and 7 $Cl^-$ ions were added to neutralize the system. Standard Martini lipid topologies were used [6,7]. The compositions of the systems are shown in Table S1.

**Table S1.** Composition of the CG systems. The numbers of lipids in the upper and lower monolayers are given in parentheses.

| Component | POPG | POPE |
| --- | --- | --- |
| Protein, beads | 1127 | 1127 |
| POPE | – | 192 (96/96) |
| POPG | 192 (96/96) | – |
| PW | 3600 | 3600 |
| $Na^+$ / $Cl^-$ | 185 / 0 | 0 / 7 |
| Buffer beads | 26 | 26 |
| Total number of beads | 14442 | 14264 |
| Hexagonal box vector, nm | 9.35 | 9.35 |

#### S2. Collective variable and restraints

Let $c$ and $n$ be the long axes of the C- and N-domains, $d$ the vector from the COM of the C-domain to the COM of the N-domain, and $u = \frac{(d_x, d_y, 0)}{\sqrt{d_x^2 + d_y^2}}$ the unit vector along its projection onto the XY plane. Then

$$\varphi = atan2(u \cdot (c \times n),\ c \cdot n - (c \cdot u)(n \cdot u)),$$

where the second argument of atan2 is the scalar product of the components of $c$ and $n$ perpendicular to $u$, and the first argument is the projection of their vector product onto $u$. Thus $\varphi$

is the rotation angle of the long axis of the N-domain relative to the long axis of the C-domain around *u*, and $\varphi = 0$ for parallel long axes, as in the native structure.

$\varphi$ was implemented as a transformation pull coordinate of GROMACS, which is computed from eight passive pull coordinates (the X, Y and Z components of *c* and *n* and the X and Y components of *d*). For $|\varphi| \geq 175°$ both arguments of atan2 were inverted. This shifts the CV by exactly 180° and moves the discontinuity of atan2 to $\varphi = 0$, which is never visited in these windows, while the direction of rotation is preserved. Inversion of only one argument would mirror the direction of rotation instead.

Three additional restraints were applied in the first CG stages (see below). First, the angle between the long axis of the C-domain and the Z axis was restrained at 12° with the force constant of 10000 kJ $mol^{-1}$ $rad^{-2}$. This keeps the orientation of the C-domain fixed, so it serves as a reference frame for the N-domain rotation. Second, the Z distance between the COM of the N-domain and the COM of the bilayer was restrained at zero with the force constant of 1500 kJ $mol^{-1}$ $nm^{-2}$. This keeps the N-domain inside the membrane. The bilayer is a periodic group larger than half of the box, so its COM is computed with cosine weighting [8]. Such a COM is defined only in one dimension, which is why this restraint acts along Z only. Third, the lateral (XY) distance between the COMs of the domains was restrained by the flat-bottom potential with the force constant of 200 kJ $mol^{-1}$ $nm^{-2}$. The reference distance is set to its initial value in each window, and the potential acts only when the distance exceeds it. This prevents the separation of the domains without restricting their approach. The domains are larger than a quarter of the box, so their COMs were computed with the explicit reference atoms (BB beads of residues 118 and 233 for the N-domain and the C-domain, respectively).

### S3. CG simulation protocol

The rotation was driven by the angle $\xi = atan2\left(\frac{a_x d_y - a_y d_x}{\sqrt{d_x^2 + d_y^2}}, -a_z\right)$, where $a_x$, $a_y$, $a_z$ are the components of the long axis of the N-domain and $d_x$, $d_y$ are the X and Y components of the inter-domain vector.

$\xi$ is the angle between the long axis of the N-domain and the membrane normal around the projection of the inter-domain vector. The moving umbrella potential with the force constant of 10000 kJ $mol^{-1}$ $rad^{-2}$ moved at the rate of $1.57 \cdot 10^{-5}$ rad/ps (~0.9°/ns) in both directions from the native orientation. All restraints described above and the restraints of the lipid head groups (see stage 1 below) were applied. Three independent rotations in each direction were performed. The value of $\varphi$ was computed for the frames saved every 0.5 ns, and for each window the frame with $\varphi$ closest to the center of the window was taken and truncated as described above. For 8 windows near the native orientation (from −15.0° to +4.1°) the truncated starting structure without rotation was used. This gave three independent replicas of all 160 windows.

Each window was energy minimized by the steepest descent method and equilibrated in four steps with increasing time step: 100 ps with the time step of 2 fs and new random velocities at

300 K, 200 ps with 5 fs, 500 ps with 10 fs and 2 ns with 20 fs. The $\lambda$-dynamics was switched off during energy minimization and switched on in all subsequent steps. The umbrella potentials and all restraints were applied during the equilibration.

*Stage 1 (500 ns).* All restraints described above were applied. In addition, the Z coordinate of the phosphate (PO4) bead of each lipid was restrained at its initial value with the force constant of 1000 kJ $mol^{-1}$ $nm^{-2}$, while the lateral motion of the lipids was not restricted. This prevents large deformations of the bilayer while the system relaxes after the steered rotation.

*Stage 2 (2.5 μs).* The restraints of the lipid head groups were removed. This stage is longer than the others because the PMF continued to change after 500 ns due to the slow relaxation of the bilayer around the rotated N-domain.

*Stage 3 (500 ns).* The restraint of the Z position of the N-domain was removed.

*Stage 4 (500 ns).* The flat-bottom restraint of the lateral distance between the domains was removed.

*Stage 5 (1 μs).* The restraint of the tilt of the C-domain was removed. Only the umbrella potential was applied at this stage.

*Stage 6 (1 μs).* The inter-helical elastic network was removed, while the network within the helical segments was kept. This stage shows how the inter-helical network influences the free energy of rotation.

#### S4. Analysis

In the computation of the PMFs the first 30% of each window was discarded as equilibration, except for stage 2, where only the last 500 ns were used. The windows of all replicas of the same stage were combined into a single data set (480 windows for three replicas). The errors were estimated by splitting the data of each window into five consecutive parts of equal length. The PMF was computed for each part and shifted by a constant to the best agreement with the PMF of the whole data set. The error is the standard deviation of these five PMFs at each value of the CV. The same procedure was used for the AA PMFs.

The internal deformation of each domain was measured by the RMSD of its BB beads from the native CG structure after fitting this domain to its native structure separately, averaged over the last 500 ns of each window. The density of the phosphate beads along the membrane normal was computed relative to the bilayer center over the last 70% of each window and averaged over the membrane plane. Its change was computed relative to the two windows closest to the native orientation and normalized by the peak density of this reference profile.

In the AA simulations the mean charges were computed in the same way over the second half of each window. In order to separate the systematic changes of protonation from the fluctuations between neighboring windows, the windows were grouped by the orientation of the N-domain: native ($|\varphi| < 30°$) and horizontal ($-120° < \varphi < -60°$ and $60° < \varphi < 120°$). The mean charge of each residue was computed for each group. Its error is the standard deviation between the replicas in CG and the standard error over the windows in AA. Only the residues whose mean charge differs between the horizontal and the native groups by more than 0.15 e consistently in all CG replicas or by more than two standard errors in AA are shown. In order to relate the protonation to the environment of the residues, the number of water oxygen atoms within 0.45 nm, the number of lipids with polar head group atoms (P and O11–O14 of the phosphate, N of PE, OC2 and OC3 of PG) within 0.5 nm and the number of carbon atoms of the lipid tails within 0.5 nm of the charged atoms of each titratable side chain were computed in the AA windows of both groups over the same part of the trajectories.

The inverted states reached by the rotation in the ccw and cw directions were compared in the CG simulations at stage 6. In each frame the protein was made whole, and the BB beads of the C-domain were fitted to the C-domain of the native state (the window at $\varphi \approx 0$ of replica 1), so the position and the orientation of the N-domain are measured relative to the C-domain. For Figure 9, the windows within ±5 windows (±13.6°) of the bottom of the inverted well of the pooled PMF were considered in each replica, and the RMSD of the BB beads of the N-domain between the mean structures of these windows over the last 500 ns was computed. One window was chosen in each replica such that the sum of the pairwise RMSDs between the three replicas is minimal, and the frame closest to the mean structure of this window is shown. For Figure 10, all frames of the three windows at the bottom of the inverted well of the pooled PMF were used for both membranes, both directions and all replicas (36 windows, last 500 ns, one frame per 0.8 ns, 22 536 frames in total). All these frames were fitted to the same native state in POPG. The distance between two frames was measured by the RMSD of the BB beads of the N-domain helices (residues 7–36, 42–69, 75–101, 104–137 and 143–184) without an additional fit; the loops were excluded because of their high flexibility. The coordinates were reduced to 50 principal components (99.7% of the variance), which were used to compute the two-dimensional t-SNE map[9] (perplexity 50) and to cluster the frames with HDBSCAN[10] (minimal cluster size 300 frames), both as implemented in scikit-learn[11]. Two residues are considered to be in contact if any pair of their beads is closer than 0.6 nm, and the probability of a contact is the fraction of frames where it exists.

#### S5. Conversion to the all-atom representation

The AA windows were not simulated as a continuous chain. Each window was started independently from one CG structure, and three CG replicas give three candidate structures for each window. The replicas differ in slow degrees of freedom, which are not described by $\varphi$ (see Results). If the structures in neighboring windows come from different states, the AA windows sample different states at close values of $\varphi$, and these differences do not relax during the AA simulations. That is why one candidate was selected for each window such that the structures in the neighboring windows are as similar as possible. The difference between two structures was measured by the weighted distance RMSD of the BB beads of the helical segments of both domains, which does not require any fitting. The pairs of beads separated by more than two residues were divided into three blocks (within the N-domain, within the C-domain and between the domains) with equal weights. The pairs within each block were weighted by $1/[1 + (r/r_0)^2]$, where r is the mean distance of the pair and $r_0$ = 1 nm, so the distant pairs contribute less. The sequence of candidates through all 160 windows was found by dynamic programming in two steps. First, the smallest possible value of the largest difference between the neighboring windows was found. Second, the sequence with the smallest sum of the squared differences was selected among the sequences that do not exceed this value. The largest difference is 0.29 nm in POPG and 0.28 nm in POPE, while it is 0.61 nm and 0.64 nm if only replica 1 is used. The mean difference is 0.15 nm in POPG and 0.14 nm in POPE (0.19 nm for replica 1 only). The selected sequences contain the structures of all three replicas: 42, 70 and 48 windows from replicas 1, 2 and 3 in POPG and 51, 51 and 58 windows in POPE. The values of φ in the selected structures deviate from the centers of the windows by less than 5.3°.

CG2AT2 recognizes only the standard Martini model, so the structures were prepared as follows. The satellite particles of PW were removed, leaving one standard water bead per molecule, which is converted to four TIP3P molecules. The dummy beads of the polarizable side chains were removed. The buffer beads were also removed since they have no AA counterpart and their topology charge is zero. The *de novo* mode of CG2AT2 was used since it follows the CG backbone in each window and preserves the orientation of the domains, while the alignment of the reference AA structure failed for strongly rotated windows. The conversion failed at the first attempt in 4 windows and succeeded at the second attempt.

In contrast to the CG model, all aspartate, glutamate, histidine, arginine and lysine residues were titrated in AA simulations, which gives 45 titratable sites. The protein contains 6648 atoms in this representation. No elastic network was used in AA simulations, so the folds of the domains are maintained by the force field only. The pull groups were rebuilt from the same residues as in the CG model, so the CV is defined identically at both levels of resolution. The Cα atoms of residues 118 and 233 were used as the reference atoms for the COMs of the domains. Each system contains 90 buffer molecules. The systems were neutralized by $Na^+$ and $Cl^-$ ions in the state where all titratable groups are protonated. The compositions of the AA systems are shown in Table S2.

**Table S2.** Composition of the AA systems.

| Component | POPG | POPE |
| --- | --- | --- |
| Protein, atoms | 6648 | 6648 |
| POPE | – | 192 |
| POPG | 192 | – |
| TIP3P water | 15029 | 14317 |
| $Na^+$ | 185 | – |
| $Cl^-$ | 21 | 28 |

| | | |
|---|---|---|
| Buffer molecules | 90 | 90 |
| Total number of atoms | 76415 | 73717 |

The centers of the umbrella potentials were set to the same values as in the CG simulations, so the windows are spaced evenly. The COM of a group in the AA representation is computed from all its atoms, which does not coincide exactly with the COM of the CG beads. Thus the initial AA structures deviate from the centers of their windows by −0.2° on average (standard deviation 1.4°, at most 4.7°). The umbrella potential moves the protein to the center of the window in the beginning of the simulation, and this part of the trajectory is discarded in the computation of the PMF.

#### S6. AA simulation protocol

Each window was energy minimized by the steepest descent method (5000 steps) and equilibrated in two steps with the heavy atoms of the protein restrained by harmonic potentials with the force constant of 1000 kJ $mol^{-1}$ $nm^{-2}$. First, the system was simulated for 100 ps with the time step of 1 fs and new random velocities at 303.15 K, while the $\lambda$ coordinates were kept fixed. This allows water and ions to relax around the initial protonation state of the protein. Then the system was simulated for 10 ns with the time step of 2 fs and $\lambda$-dynamics switched on.

The $\lambda$ coordinates were initialized anew at the start of production. Each window was simulated for 500 ns, and the windows with the centers from −217° to +90° were extended to 1 μs. The first 166–170 ns of each window (74–175 ns in POPE) were simulated with the time step of 2 fs. Then the simulations were continued with hydrogen mass repartitioning (HMR) and the time step of 4 fs. The masses of the hydrogen atoms of the protein and lipids were increased to 3.024 u at the expense of the bonded heavy atoms, while water was not changed, as in the HMR protocol of CHARMM-GUI [12,13]. With this time step 67 of 320 windows failed within ~170 ns, mostly due to GPU memory access faults, which never happened with 2 fs. Thus all windows were continued from their last checkpoints with HMR and the time step of 3 fs. At each change of the time step the $\lambda$ coordinates were set to their last saved values. The PMFs were computed from all production data after discarding the first 30% of each window.

#### S7. Simulation parameters

In CG simulations the reaction-field method [14] was used for electrostatics with the relative dielectric constant of 2.5, the reaction-field dielectric constant of infinity and the cutoff of 1.1 nm. The Van der Waals interactions were cut off at 1.1 nm with the potential-shift modifier. The temperature of 300 K was maintained with the coupling time of 1 ps. The pressure coupling time was 12 ps and the compressibility was $3 \cdot 10^{-4}$ $bar^{-1}$. An integration time step of 20 fs was used in production simulations. The internal constraints of PW were handled by the LINCS algorithm [15]. The constant-pH simulations were performed at pH 7.2. The reference $pK_a$ values and the parameters of the free energy correction for the titratable residues and the buffer were taken from Aho *et al.* [4]. The mass of the $\lambda$ particles was 10 u, the coupling time of the $\lambda$ thermostat was 2 ps, and the height of the barrier of the double-well potential was 7.5 kJ/mol. The charge constraint with the buffer particles was used to keep the system neutral [5].

In AA simulations the long-range electrostatics was computed with the particle mesh Ewald method [16] with the cutoff of explicit short-range electrostatic interactions at 1.2 nm. The force-switch cutoff of the Van der Waals interactions was used between 1.0 and 1.2 nm. The temperature of 303.15 K was maintained separately for the solute and the solvent with the coupling time of 1 ps. The pressure coupling time was 5 ps and the compressibility was $4.5 \cdot 10^{-5}$ $bar^{-1}$. Integration steps of 2, 4 and 3 fs were used in production simulations (see above), with the bonds to hydrogen atoms converted to rigid constraints using the LINCS algorithm [15]. The constant-pH simulations were performed at pH 7.2 with the parameters of the CHARMM36m titratable residues from [17]. Histidine was described by three states (doubly protonated and two neutral tautomers) with the multistate charge constraints. The mass of the $\lambda$ particles was 5 u, the coupling time of the $\lambda$ thermostat was 2 ps, and the height of the barrier was 7.5 kJ/mol.

The positions of the pulled groups were saved every 200 ps in CG and every 1 ps (3 ps with the time step of 3 fs) in AA simulations. Preparation of the systems, conversion of the structures, construction of the index groups and analysis were performed with custom Python scripts based on the pymolar bindings of the MolAR molecular modeling library [18].
